# Beyond Housekeeping Genes: Transcriptome-Guided Discovery of *bepA* and *csdA* for Precise RT-qPCR Normalization in Photodynamically Stressed *Escherichia coli*

**DOI:** 10.64898/2026.12.18.775221

**Authors:** Natalia Burzyńska-Młotkowska, Anna Wróblewska, Michał Wojciech Szcześniak, Mariusz Grinholc

**Affiliations:** Laboratory of Photobiology and Molecular Diagnostics, Intercollegiate Faculty of Biotechnology, University of Gdansk and Medical University of Gdansk, 80-307 Gdansk, Poland; Laboratory of RNA Biology, Institute of Human Biology and Evolution, Adam Mickiewicz University in Poznan, 61-614 Poznan, Poland

**Keywords:** RT-qPCR, *Escherichia coli*, reference genes, aPDI, aBL

## Abstract

Quantitative PCR remains the standard method for targeted analysis of bacterial gene expression, but the reliability of results depends on normalization against reference genes whose expression is stable under the conditions studied. Reference genes established for *Escherichia coli* have been validated mainly in growth-related contexts, and their suitability for photodynamic treatments has been examined mostly for one condition at a time.

We identified candidate reference genes directly from RNA-seq profiles of *E. coli* BW25113 exposed to five mechanistically distinct photodynamic and blue-light treatments. Genes were ranked using a composite stability score combining expression variability, genome-wide pairwise stability, systematic shifts between untreated and treated samples, and differential-expression frequency. The fifteen top-ranked candidates and four conventional reference genes (*cysG*, *gyrA*, *ihfB*, *rpoD*) were evaluated by RT-qPCR across six treatment conditions. geNorm and NormFinder identified *csdA*, *amiB,* and *bepA* as the most stable genes and *rpoD* as the least stable of all nineteen. According to the geNorm pairwise variation criterion, two reference genes were sufficient for normalization across the conditions tested (V_2/3_ = 0.073). The ranking procedure is available as open-source code and a browser-based tool.

In this experimental system, transcriptome-guided screening identified reference gene candidates that showed greater RT-qPCR stability than the four conventional genes evaluated. These findings highlight the importance of validating genes for normalization under each specific experimental condition and demonstrate the value of RNA-seq-based approaches as an effective strategy for identifying stable and reliable reference genes. We therefore recommend *bepA* and *csdA* as a normalization pair for RT-qPCR analysis of *E. coli* BW25113 under the tested photodynamic conditions.

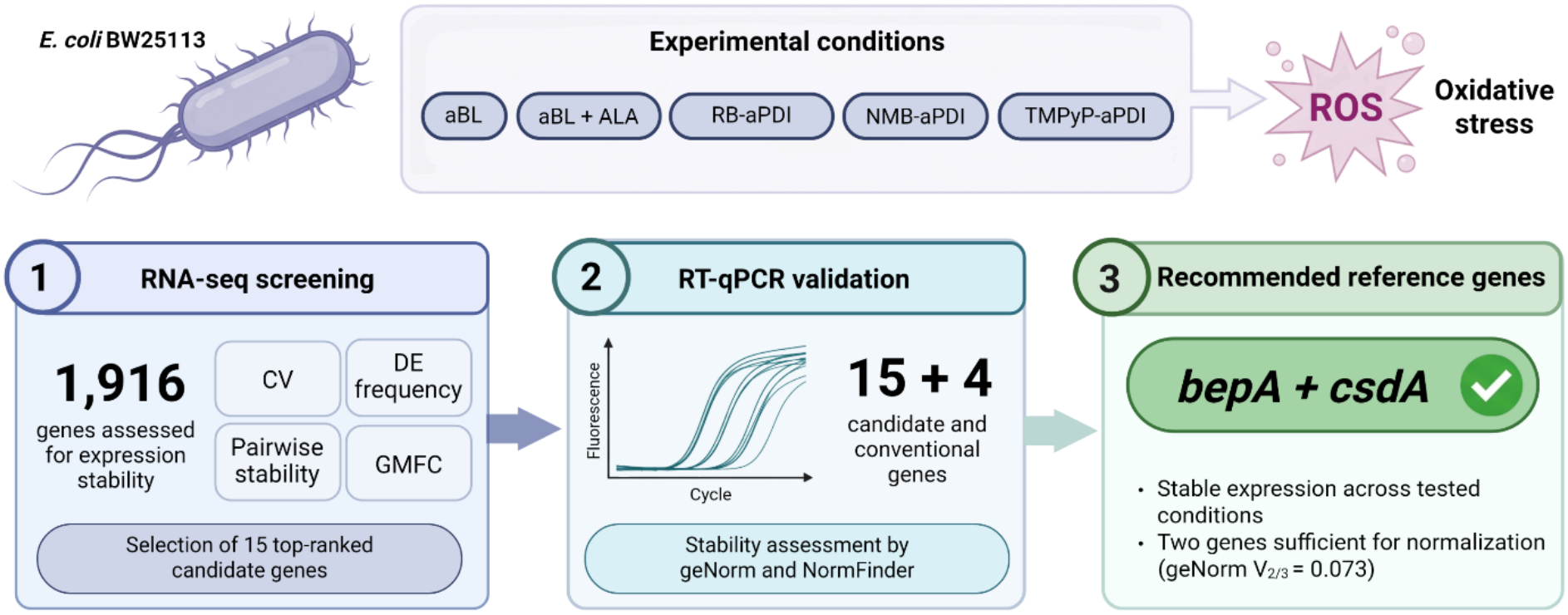
Graphical abstract.

## Introduction

Reverse transcription quantitative PCR (RT-qPCR) remains widely used for targeted quantification of bacterial transcripts and for validation of high-throughput transcriptomic data^1^. Its accuracy critically depends on appropriate normalization, which is required to account for technical variation arising from differences in RNA integrity, template input, and reverse-transcription efficiency. Normalization to one or more internal reference genes is the most commonly used strategy. However, a central requirement of this approach is that reference transcript abundance remains stable across the experimental conditions being compared ^1–3^. When this requirement is not met, normalization bias can substantially distort both the magnitude and interpretation of expression changes ^2,3^.

In bacterial RT-qPCR studies, commonly used or evaluated reference genes include 16S rRNA and genes involved in fundamental cellular processes, such as *gyrA*, *gyrB*, *recA*, *rpoA*, *rpoB*, *gapA*, *rho,* and *gmk* ^4^. These candidates are often selected because of their presumed constitutive or housekeeping functions, although their expression stability is not always verified under the specific experimental conditions examined. Studies in *E. coli* have demonstrated that the suitability of conventional reference genes is condition-dependent. For example, normalization using *rrsA* (16S rRNA) or *ihfB* produced misleading estimates of target-gene expression during recombinant protein overproduction, whereas *cysG*, *hcaT* and *idnT* showed greater stability ^5^. The relative stability of *cysG*, *hcaT* and *rrsA* also differed among *E. coli* strains exposed to salt and organic acid stress ^6^. Moreover, ribosomal RNA is generally much more abundant than typical mRNA transcripts and differs substantially from mRNA in its stability and turnover, potentially limiting its suitability for normalization when the targets of interest are protein-coding transcripts ^7^. Consequently, a reference gene validated in one experimental system cannot be assumed to remain stable under another and should be evaluated under the specific biological conditions investigated.

Antimicrobial photodynamic inactivation (aPDI) and antimicrobial blue light (aBL) are light-based antimicrobial approaches that generate reactive oxygen species through the excitation of exogenous or endogenous photosensitizers, respectively. In aPDI, an externally supplied photosensitizer is activated using light corresponding to its absorption spectrum ^8^, whereas aBL excites naturally occurring bacterial chromophores, particularly porphyrins absorbing within the 400-470 nm range ^9^. Following photoexcitation, the photosensitizer may undergo intersystem crossing to a longer-lived triplet state, from which it can participate in different photochemical reactions. Type I reactions involve electron transfer and the subsequent generation of superoxide (0_2_•^-^), hydrogen peroxide (H_2_0_2_), and hydroxyl radicals (HO•), whereas Type II reactions involve direct energy transfer to molecular oxygen, resulting in the formation of highly reactive singlet oxygen (¹O₂) ^8^. Because photodynamic treatments induce oxidative damage to multiple cellular targets, they are generally considered to have a lower potential for stable resistance development than conventional antibiotics ^10^. Characterization of bacterial responses to these treatments increasingly relies on transcriptomic profiling, complemented by RT-qPCR validation of genes of interest ^11,12^.

Photodynamic treatments pose a specific challenge for RT-qPCR normalization. Acute ROS generation can induce extensive transcriptional reprogramming involving oxidative, envelope, and heat-shock responses, together with changes in bacterial metabolism and growth ^11–13^. Such widespread transcriptional changes may compromise the stability of conventional housekeeping genes. Furthermore, photodynamic treatments employing chemically distinct photosensitizers may differ in photosensitizer localization, ROS-generating mechanisms, and primary cellular targets ^8^. A reference gene suitable for comparative analysis of photodynamic responses must therefore remain stable across mechanistically distinct treatments.

Candidate reference genes are commonly selected from a predefined set of housekeeping genes and subsequently ranked using stability algorithms such as geNorm, NormFinder, BestKeeper, and the comparative ΔCt method ^2,14–16^. Although this approach enables systematic comparison of the selected candidates, its ability to identify the most suitable normalizers depends on the composition of the initial panel. It therefore excludes potentially stable genes that were not considered in advance. RNA-seq allows candidate reference genes to be identified directly from genome-wide expression profiles, without limiting the analysis to conventional housekeeping genes ^17^. Transcriptome-guided reference gene discovery has been successfully applied in several biological systems, including bacteria ^18,19^. However, previous studies evaluating reference genes under photodynamic or antimicrobial blue-light stress have relied primarily on predefined candidate panels rather than transcriptome-wide screening ^20,21^.

We hypothesized that transcriptome-wide analysis across mechanistically distinct photodynamic treatments would identify genes with stable expression irrespective of the photosensitization mechanism. We further expected that combinations of these genes would provide robust RT-qPCR normalization across treatment conditions. Accordingly, this study aimed to identify and experimentally validate reference genes for RT-qPCR analysis of *E. coli* exposed to five distinct photodynamic treatment modalities: antimicrobial blue light (aBL), aBL combined with 5-aminolevulinic acid (aBL+ALA), and photodynamic inactivation mediated by Rose Bengal (RB), New Methylene Blue (NMB), or TMPyP. Candidate genes were selected from an RNA-seq dataset covering all five treatments using a custom composite stability score integrating overall expression variability, pairwise stability, systematic between-group shifts, and differential-expression frequency. The ranking procedure is provided as open-source code and as a browser-based tool applicable to other expression datasets. Fifteen top-ranked candidates and four conventional reference genes were subsequently evaluated by RT-qPCR across the experimental conditions, ranked using established reference-gene stability algorithms, and assessed for their suitability for gene-expression normalization.

To our knowledge, this study provides the first systematic, transcriptome-guided identification and experimental RT-qPCR validation of reference genes in *E. coli* across multiple, mechanistically distinct photodynamic and blue-light treatments. We demonstrate that conventional reference genes, most notably the widely used sigma factor *rpoD*, undergo massive transcriptional regulation under light-induced reactive oxygen species (ROS) stress, to the extent that improper normalization can artificially reverse the apparent direction of target gene regulation (e.g., *degP*). To overcome this critical limitation, we utilized RNA-seq profiles to identify non-classical candidate genes spanning diverse cellular functions. Through rigorous multi-algorithm evaluation (geNorm and NormFinder) across five distinct photodynamic modalities, we establish and recommend the novel gene pair *bepA* and *csdA* as a robust, unbiased normalization standard for quantitative gene expression analysis in *E. coli* subjected to light-based antimicrobial strategies.

## Materials & Methods

### Bacterial strain and culture conditions

*Escherichia coli* BW25113, the parental strain of the Keio collection, was used for both RNA-seq and RT-qPCR analyses. Bacterial cultures were prepared according to the protocol described previously ^13^. Briefly, cells were cultivated in M9 minimal medium supplemented with 0.4% glucose, 0.2 mM MgSO_4_, and 0.1 mM CaCl_2_. Overnight cultures were incubated at 37°C for 18 h with shaking at 150 rpm and subsequently diluted 1:25 into fresh supplemented M9 medium. Cultures were then grown for approximately 5.5 h under the same conditions to reach the mid-log phase before photodynamic treatment.

### Photodynamic treatments

Photodynamic treatments were performed according to the previously established protocol ^13^. Briefly, mid-log-phase *E. coli* cultures were exposed for 30 min to one of five sub-lethal photodynamic conditions: antimicrobial blue light (aBL), aBL combined with 5-aminolevulinic acid (aBL+ALA), rose bengal-mediated aPDI (RB), new methylene blue-mediated aPDI (NMB), or TMPyP-mediated aPDI. Illumination was performed using LED light sources emitting at 415, 522, or 633 nm, depending on the treatment. Treatment parameters were selected to produce an approximately 1 log_10_ CFU/mL reduction in bacterial viability. Detailed photosensitizer concentrations, light-source specifications, irradiance values, and fluences have been reported previously ^13^.

### RNA-seq data and differential expression analysis

RNA-seq datasets analyzed in this study were generated in that study ^13^. Briefly, following RNA extraction and rRNA depletion, libraries were prepared and sequenced using paired-end 150-bp reads on an Illumina NovaSeq X platform. Raw sequencing data were quality-checked, trimmed, mapped to the *E. coli* K-12 reference genome (ASM584v2), and quantified using the previously established workflow ^13^. For the purpose of the stability ranking, a gene was counted as differentially expressed in a given contrast whenever its Benjamini-Hochberg-adjusted p-value was below 0.05. At least three independent biological replicates were analyzed per condition.

### Transcriptome-guided selection of candidate reference genes

Candidate reference genes were identified from the RNA-seq dataset (43 samples: 7 untreated controls, 9 light-only, 12 photosensitizer-only, and 15 fully treated aBL/aPDI) using a custom transcriptome-wide stability-ranking pipeline **(see Data and code availability)**. RSEM-derived transcripts per million (TPM) values and expected read counts were used as input. Sixty-one insertion-sequence (*ins*) genes, which are affected by read multi-mapping were excluded before filtering, and only genes with TPM ≥ 10 and an expected count ≥ 10 in every sample were retained. For each retained gene, overall expression variability was assessed using the coefficient of variation (CV) calculated from TPM values across all samples. Pairwise expression stability was evaluated after log₂(TPM + 1) transformation as the mean standard deviation of the expression ratios between the gene and every other retained gene. Lower values indicated greater pairwise stability. Systematic differences between untreated and exposed samples were quantified using the group mean fold change (GMFC), defined as the ratio of the highest to the lowest group mean TPM, with samples assigned to two groups: untreated controls and treated samples, the latter comprising all light-only, photosensitizer-only, and fully treated samples. Differential-expression results from 12 DESeq2 contrasts treated vs control were incorporated by determining the number of comparisons in which each gene showed a Benjamini-Hochberg-adjusted p-value below 0.05. Genes were ranked independently according to CV and pairwise expression stability, with lower values assigned higher ranks. A custom composite stability score was then calculated as:

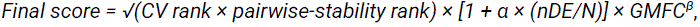

where nDE is the number of contrasts in which the gene was differentially expressed and N = 12. The differential-expression penalty weight was set to α = 3 and the group-shift exponent to β = 5. Genes were ranked in ascending order of the final score, with lower values indicating greater expression stability. Supplementary Table S1 provides the full ranking, along with expression characteristics, individual stability metrics, differential-expression frequency, penalty components, and final scores. The pipeline was implemented in Python 3.14.4. A generalized implementation that takes a single expression matrix as input (RefGene Ranker) reproduces the ranking reported here for all 1,916 genes.

The fifteen top-ranked genes, as well as four conventional reference genes, were selected for experimental validation. All nineteen candidates were subsequently subjected to RT-qPCR-based stability evaluation.

### RT-qPCR validation

The detailed description of primer design, normalization, data processing, quality control, and stability analysis is provided in the Supplementary Materials. Primer sequences and full assay characteristics are given in Table 1 and Supplementary Table S2. Quantification cycle data for all measurements are presented in Supplementary Table S3. Briefly, the stability of the fifteen selected candidates and four conventional reference genes was evaluated by RT-qPCR under the same experimental conditions as those used for RNA-seq. Independent cultures were prepared for validation. Six experimental groups were analyzed with three independent biological replicates per condition (n = 18 samples; untreated control and five photodynamic treatments). RNA isolation and cDNA synthesis were performed as described previously ^22^ with 500ng of total RNA per 20 µL reaction volume. The resulting cDNA was diluted 20-fold before qPCR analysis. SYBR Green RT-qPCR was performed in technical triplicate on a Roche LightCycler 480 II using primers designed against the *Escherichia coli* BW25113 genome (Supplementary Table S2). After quality control, mean Cq values were corrected using assay-specific inter-run calibrators and converted to relative quantities using experimentally determined amplification efficiencies. The stability of 19 reference genes was evaluated using geNorm and NormFinder, and the analysis was repeated after excluding sample aBL+ALA1, which showed a systematic shift in expression across the candidate genes (Supplementary Table S6).

**Table 1.**
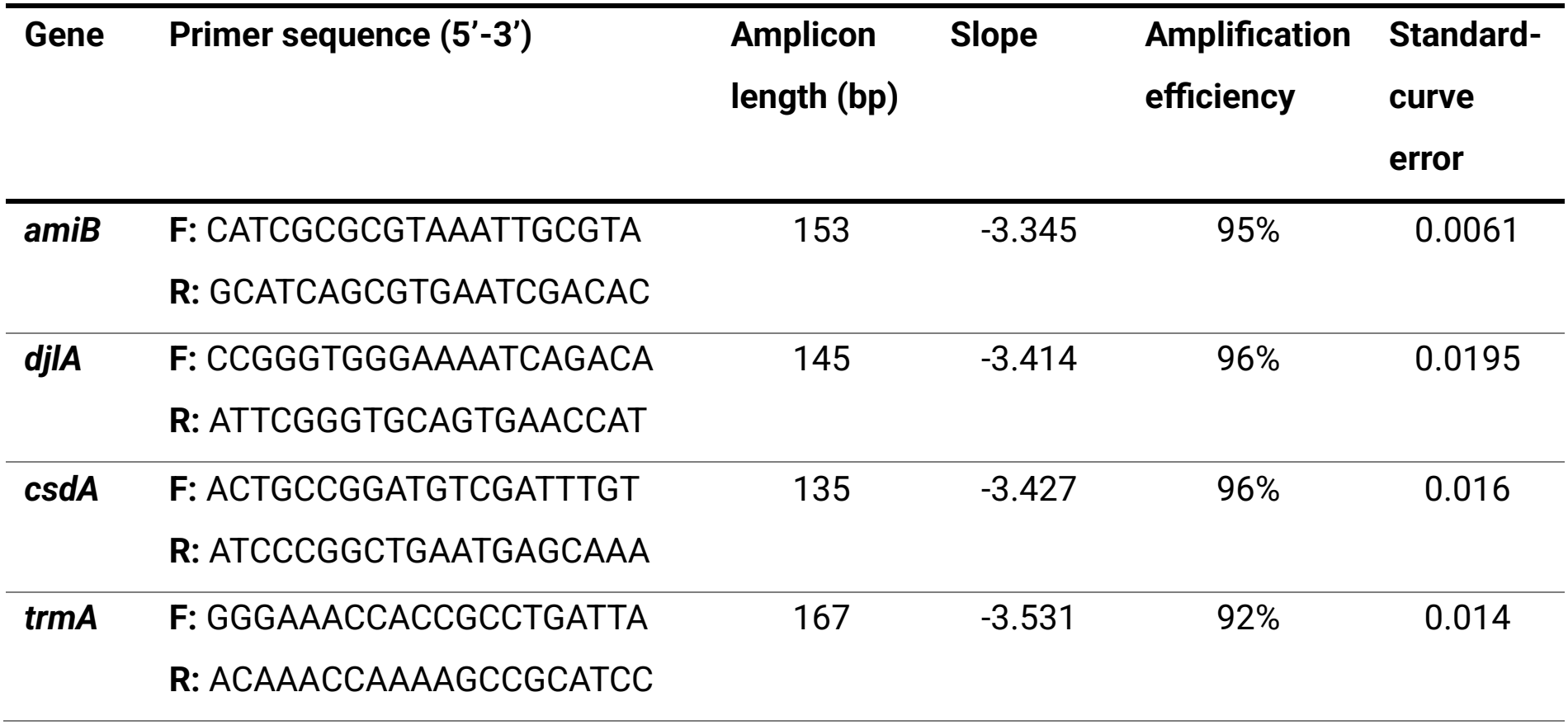
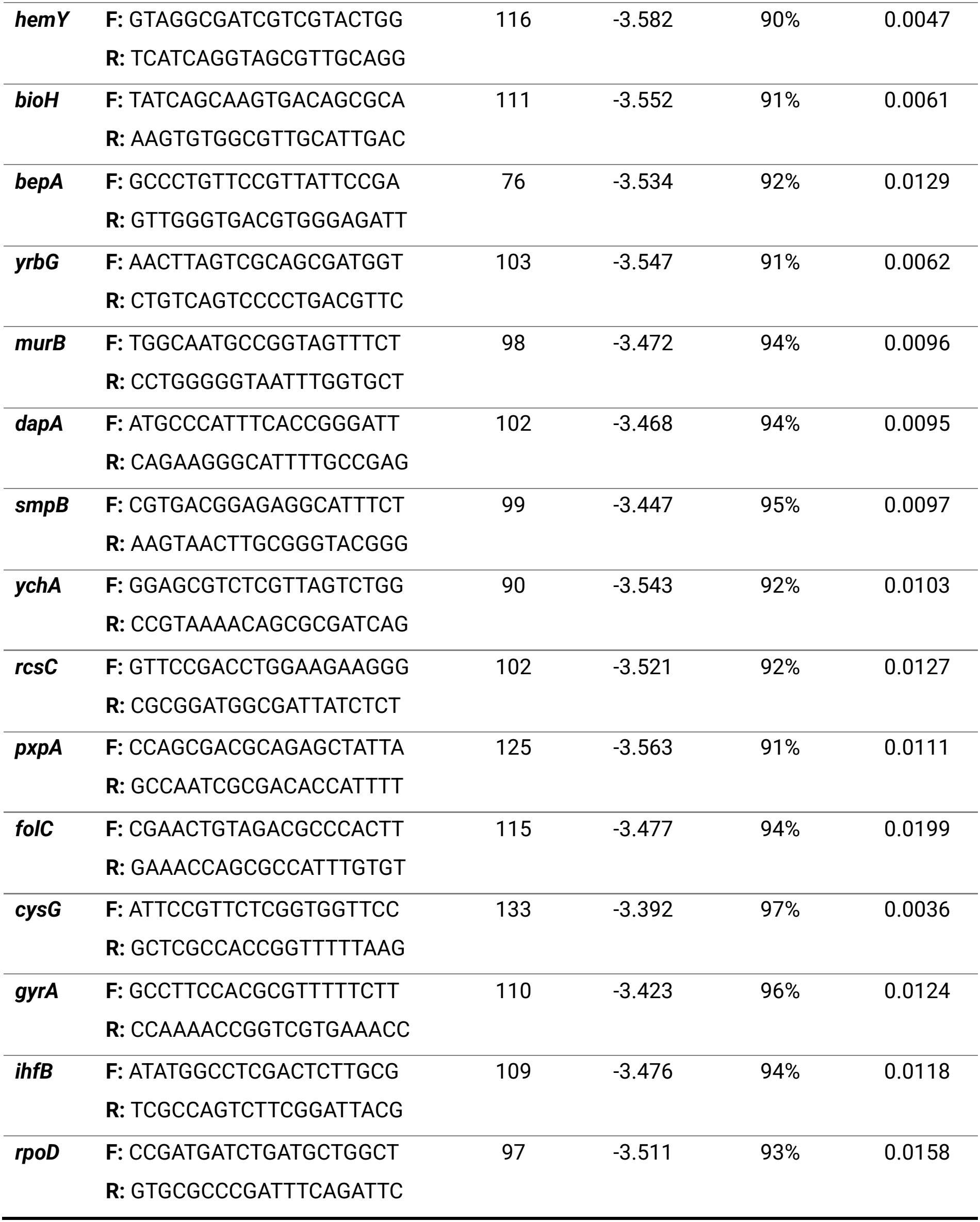
Primer sequences and qPCR amplification parameters for reference genes used in RT-qPCR validation.

### Statistical analysis

Rank correlations between the transcriptome-based and experimental rankings were calculated using Spearman’s ρ and Kendall’s τ. Expression of the conventional reference genes was analyzed on log₂-transformed values normalized to the *bepA*-*csdA* pair. Differences among the six conditions were tested separately for each gene by one-way ANOVA on log₂-transformed values, followed by Dunnett’s test comparing each treatment with the untreated control: *p < 0.05, **p < 0.01, ***p < 0.001, ****p < 0.0001. All analyses were based on three independent biological replicates per condition.

## Results

### Transcriptome-wide selection of candidate reference genes

A custom transcriptome-wide ranking pipeline was applied to identify candidate reference genes across the experimental conditions. Following the exclusion of insertion sequence– and transposon-associated genes, 1,916 genes met the expression criteria of TPM ≥ 10 and an expected count ≥ 10 in every sample and were retained for stability assessment (Figure 1A). Only 27 genes (1.4%) were not differentially expressed in any of the 12 DESeq2 contrasts, showing that a strict non-DE criterion would leave very few candidate genes. Differential-expression frequency was therefore incorporated into the composite ranking as a graded penalty. Two primary stability measures were strongly correlated across the complete gene set (Spearman ρ = 0.931 between CV rank and pairwise-stability rank). However, marked differences were observed for individual highly ranked genes (Figure 1B). For example, *trmA* ranked first by CV but 113th by pairwise stability, whereas *dapA* ranked fourth by pairwise stability and 86th by CV (Table S1). Combining the two ranks reduced the influence of genes that ranked highly according to only one stability measure.

**Figure 1.**
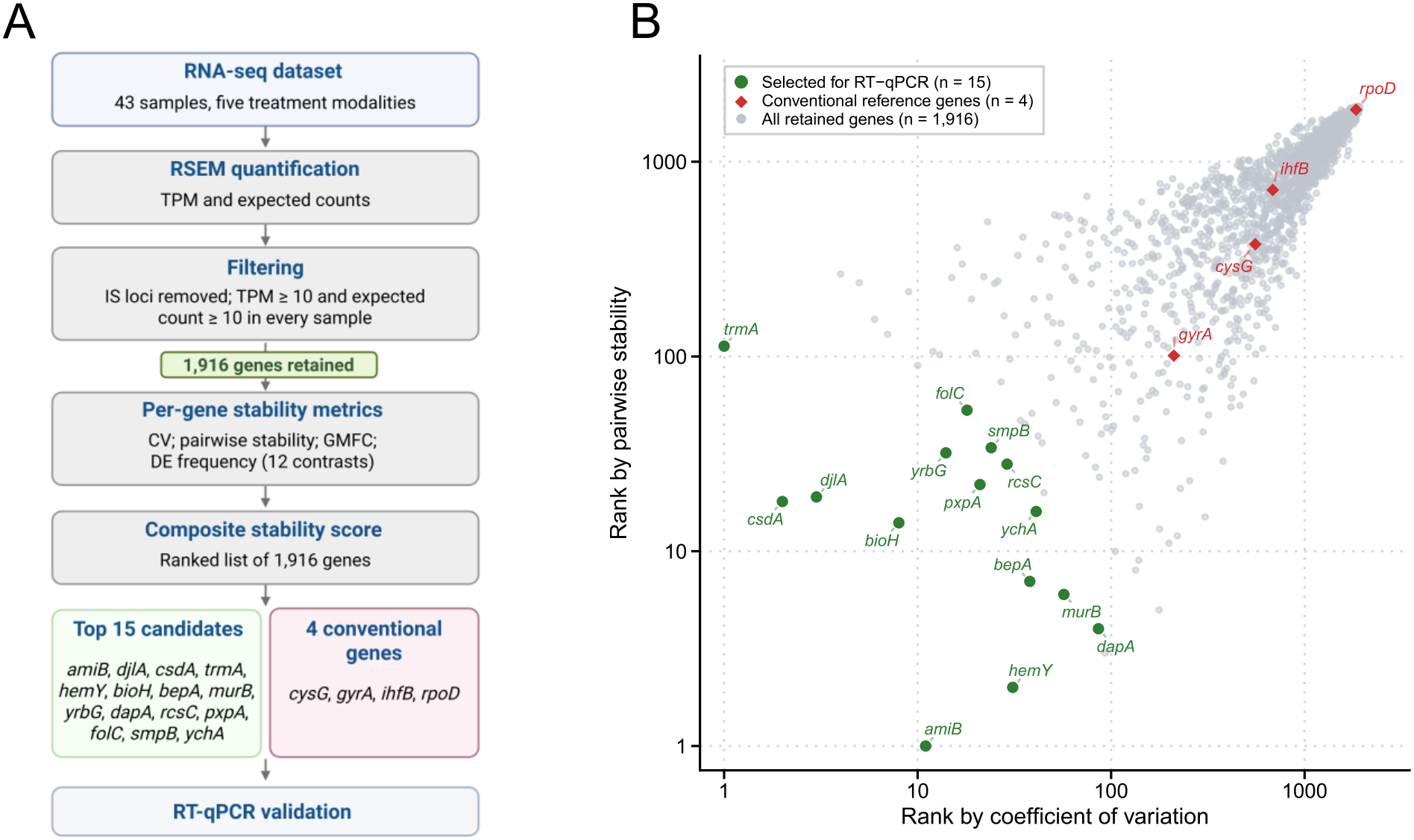
Transcriptome-guided selection of candidate reference genes. (A) Workflow for candidate selection from the RNA-seq dataset. Following exclusion of insertion-sequence loci and expression filtering (TPM ≥ 10 and expected count ≥ 10 in every sample), 1,916 genes were retained and ranked using a composite score integrating coefficient of variation (CV), pairwise expression stability, group mean fold change (GMFC), and differential-expression frequency. The fifteen highest-ranked genes, together with conventional reference genes, were selected for RT-qPCR validation. (B) CV rank versus pairwise-stability rank for all 1,916 retained genes. Selected candidates are shown in green, conventionally used *E. coli* reference genes in red, and all remaining genes in grey. Both axes are logarithmic; lower ranks indicate greater expression stability.

Genes commonly used for RT-qPCR normalization in *E. coli* were distributed throughout the ranking. The four conventional reference genes selected for experimental comparison ranked between 144 and 1,848 of 1,916 retained genes, and all were differentially expressed in at least two contrasts. Among these, *gyrA* ranked highest at position 144, followed by *cysG* and *ihfB* at 422 and 483. *rpoD* ranked lowest at position 1,848 and showed an almost threefold difference in mean expression between untreated and treated samples (GMFC = 2.98).

We selected the fifteen highest-ranked genes for experimental validation, along with four conventional reference candidates. The resulting 19-gene panel comprised *amiB, djlA, csdA, trmA, hemY, bioH, bepA, murB, yrbG, dapA*, *rcsC, pxpA, folC, smpB, ychA, cysG, gyrA*, *ihfB*, *and rpoD* (Table 2). The complete transcriptome-wide ranking and individual stability parameters are provided in Table S1, and functional annotation of genes with chromosomal positions is presented in Table S4.

**Table 2.**
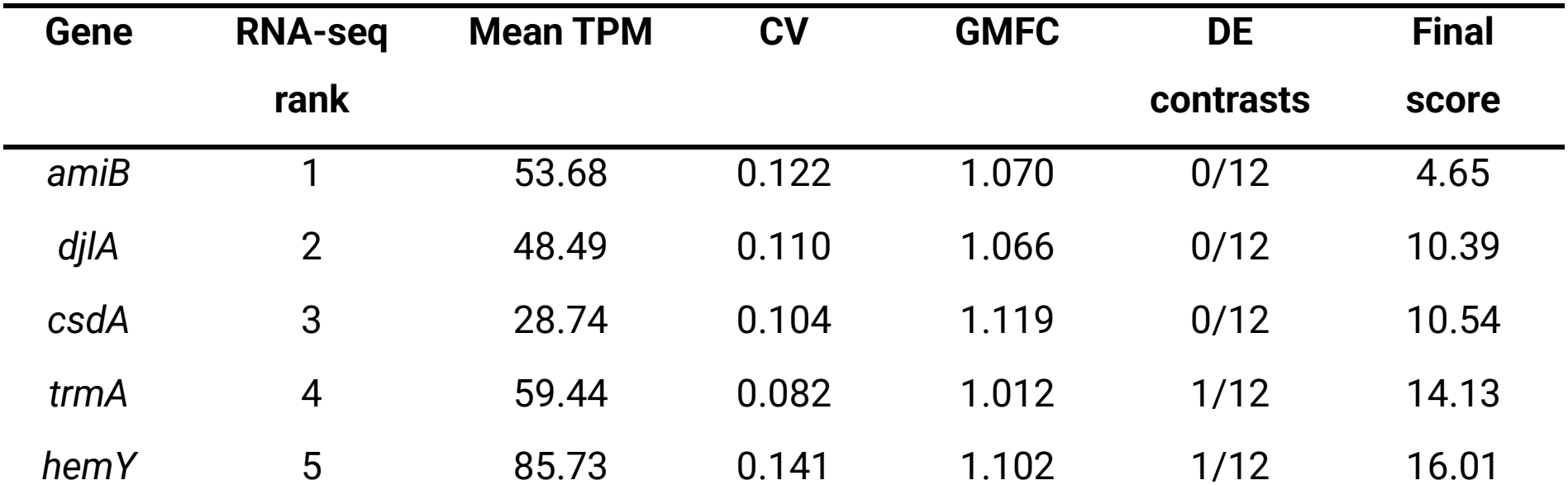
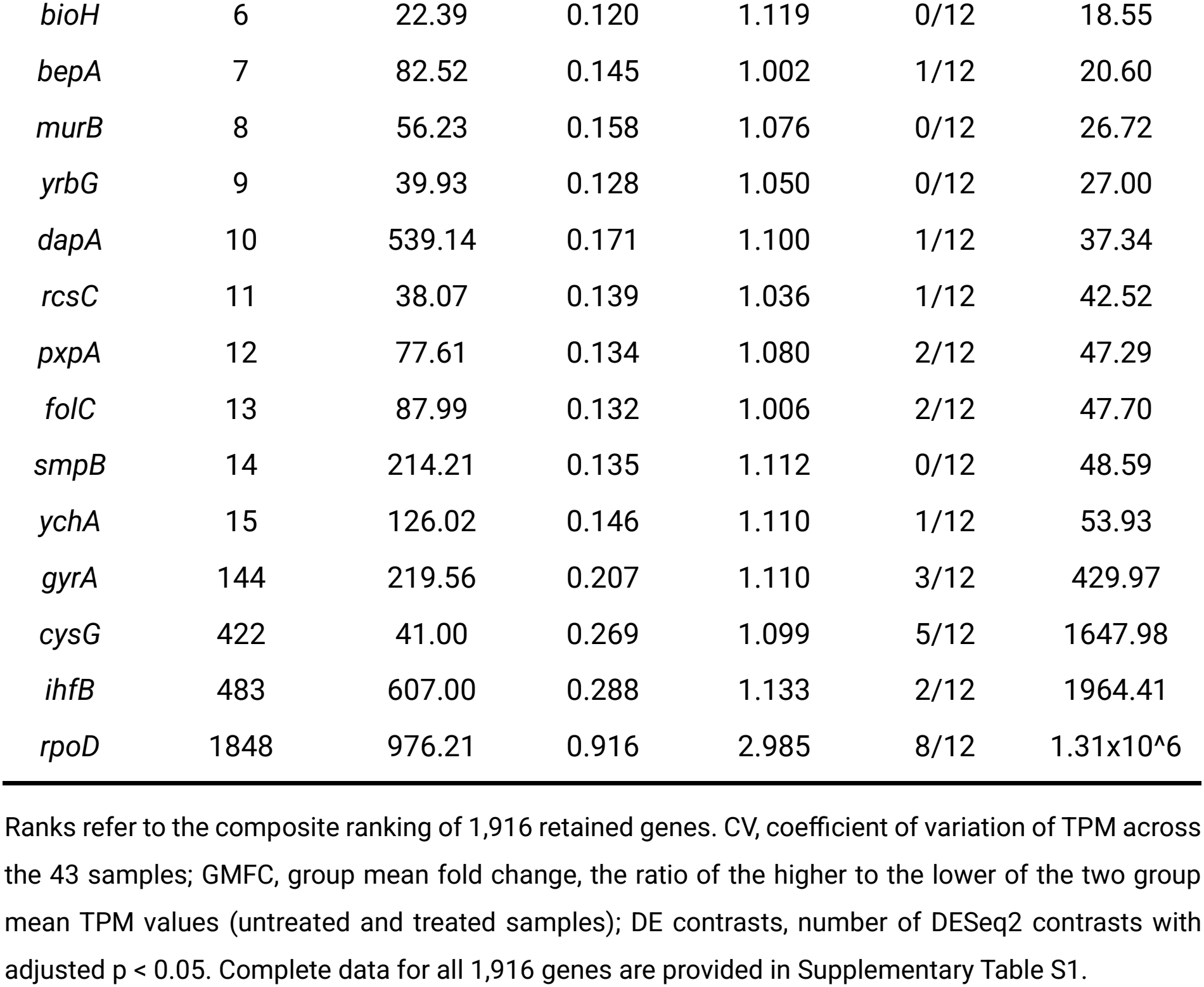
Transcriptome-wide stability parameters of the fifteen candidate reference genes selected for RT-qPCR validation.

### Expression stability of the reference gene candidates by RT-qPCR

All nineteen genes were reliably detected by RT-qPCR across the eighteen experimental samples. Mean quantification cycles (Cq) ranged from 23.39 for *rpoD* to 29.50 for *bioH* (Figure 2A). Expression level was unrelated to stability (Spearman ρ = –0.17 between mean Cq and combined stability rank), confirming that the most stable genes were not simply the most abundant transcripts.

**Figure 2.**
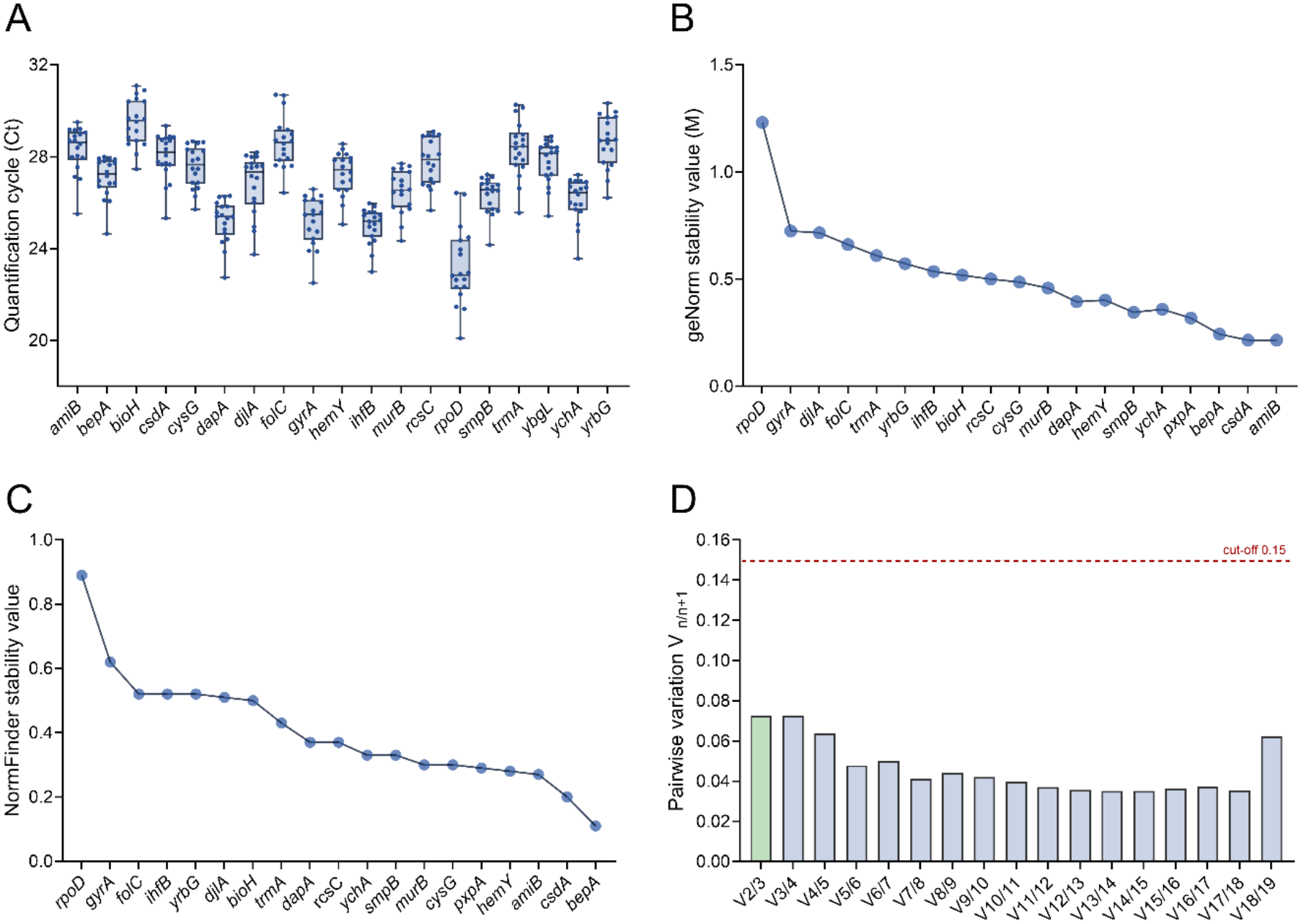
Expression stability of the nineteen genes evaluated by RT-qPCR. Fifteen transcriptome-selected candidates and four conventional reference genes were measured across eighteen samples covering six treatment conditions. (A) Distribution of quantification cycle (Cq); points show individual samples. (B) geNorm expression stability values (M). (C) NormFinder stability values. (D) geNorm pairwise variation (V_n/n+1_) between normalization factors containing n and n+1 reference genes; the dashed line marks the 0.15 threshold below which inclusion of an additional reference gene is considered unnecessary.

geNorm stability values ranged from 0.215, shared by *csdA* and *amiB*, to 1.232 for *rpoD* (Figure 2B). All nineteen genes remained below the original geNorm threshold of 1.5, but *rpoD* was the only gene to exceed the value of 1.0 applied to heterogeneous sample sets, and nine genes exceeded the more stringent criterion of 0.5. Stepwise elimination removed *rpoD* first, followed by *gyrA*, *djlA*, and *folC*, and retained *csdA* and *amiB* as the most stable pair. Pairwise variation remained below the 0.15 threshold at every step, with V_2/3_ = 0.073 (Figure 2D), supporting the use of two reference genes for normalization under the conditions tested, according to the geNorm criterion.

NormFinder produced a comparable pattern, with stability values ranging from 0.11 for *bepA* to 0.89 for *rpoD* (Figure 2C), and identified *bepA* together with *csdA* as the optimal two-gene combination. Both algorithms therefore placed *rpoD* last but differed for several intermediate genes; for instance, *dapA* ranked eighth by geNorm and eleventh by NormFinder, whereas *csdA* ranked first and second, respectively. Averaging the two rankings placed *csdA* highest (combined rank 1.5), followed by *amiB* and *bepA* (both 2.0), *pxpA* (4.5) and *hemY* (5.5) (Table 3). The four conventional reference genes occupied combined ranks 8.0 (*cysG*), 14.5 (*ihfB*), 18.0 (*gyrA*) and 19.0 (*rpoD*).

**Table 3.** RT-qPCR-based stability ranking of the fifteen candidate and four conventional reference genes according to geNorm and NormFinder analyses.

| **Gene** | **geNorm rank** | **geNorm M** | **NormFinder rank** | **NormFinder stability value** | **Combined rank** |
|---|---|---|---|---|---|
| *csdA* | 1 | 0.215 | 2 | 0.20 | 1.5 |
| *amiB* | 1 | 0.215 | 3 | 0.27 | 2 |
| *bepA* | 3 | 0.243 | 1 | 0.11 | 2 |
| *pxpA* | 4 | 0.318 | 5 | 0.29 | 4.5 |
| *hemY* | 7 | 0.402 | 4 | 0.28 | 5.5 |
| *ychA* | 5 | 0.359 | 9 | 0.33 | 7 |
| *smpB* | 6 | 0.345 | 8 | 0.33 | 7 |
| *murB* | 9 | 0.458 | 7 | 0.30 | 8 |
| *cysG* | 10 | 0.486 | 6 | 0.30 | 8 |
| *dapA* | 8 | 0.394 | 11 | 0.37 | 9.5 |
| *rcsC* | 11 | 0.500 | 10 | 0.37 | 10.5 |
| *bioH* | 12 | 0.518 | 13 | 0.50 | 12.5 |
| *trmA* | 15 | 0.609 | 12 | 0.43 | 13.5 |
| *ihfB* | 13 | 0.536 | 16 | 0.52 | 14.5 |
| *yrbG* | 14 | 0.572 | 15 | 0.52 | 14.5 |
| *djlA* | 17 | 0.716 | 14 | 0.51 | 15.5 |
| *folC* | 16 | 0.661 | 17 | 0.52 | 16.5 |
| *gyrA* | 18 | 0.725 | 18 | 0.62 | 18 |
| *rpoD* | 19 | 1.232 | 19 | 0.89 | 19 |

The combined rank was calculated as the arithmetic mean of the geNorm and NormFinder ranks. Lower values indicate greater overall expression stability.

Because sample aBL+ALA1 showed consistently elevated relative quantities across all nineteen genes, a sensitivity analysis was performed by repeating the stability assessment without this biological replicate. Exclusion of this sample did not change the combined stability ranks of the three highest-ranked candidates, *csdA*, *amiB*, and *bepA* (Table S6).

Although geNorm identified *csdA* and *amiB* as the most stable pair, NormFinder identified *bepA* and *csdA* as the most stable two-gene combination. We therefore selected *bepA* and *csdA* for subsequent RT-qPCR normalization, giving greater weight to NormFinder because it accounts for both within– and between-group variation, which is particularly relevant when comparing different photodynamic treatments.

### Concordance between the transcriptome-based and experimental rankings

To assess whether differences between the transcriptome-based and RT-qPCR rankings could be attributed to the broader range of experimental conditions included in the discovery dataset, the transcriptome-wide stability analysis was repeated using only RNA-seq samples corresponding to the six conditions evaluated by RT-qPCR: untreated controls and the five aBL/aPDI treatments. This condition-matched analysis included 22 RNA-seq samples and five DESeq2 contrasts. Following expression filtering, 1,955 genes were retained for ranking. Of the fifteen candidates selected in the original screening, ten remained among the top eleven genes in the condition-matched transcriptome-wide ranking, and all fifteen were ranked within the top thirty-nine (Table S5).

The two transcriptome-based rankings showed strong agreement among the nineteen genes evaluated by RT-qPCR (Spearman ρ = 0.84, Kendall τ = 0.73; Figure 3), with a mean absolute shift of 1.8 positions when ranked within this panel. In comparison, agreement between the transcriptome-based and experimental rankings was more limited, with the condition-matched ranking correlating slightly better with the combined geNorm-NormFinder ranking than the discovery ranking (ρ = 0.49, τ = 0.36 versus ρ = 0.41, τ = 0.30). Nevertheless, individual genes showed considerable differences in their relative positions. For example, *bepA* ranked seventh in both transcriptome-based analyses but was among the three most stable genes according to RT-qPCR, whereas *djlA*, ranked second in the discovery analysis, was among the least stable genes experimentally.

**Figure 3.**
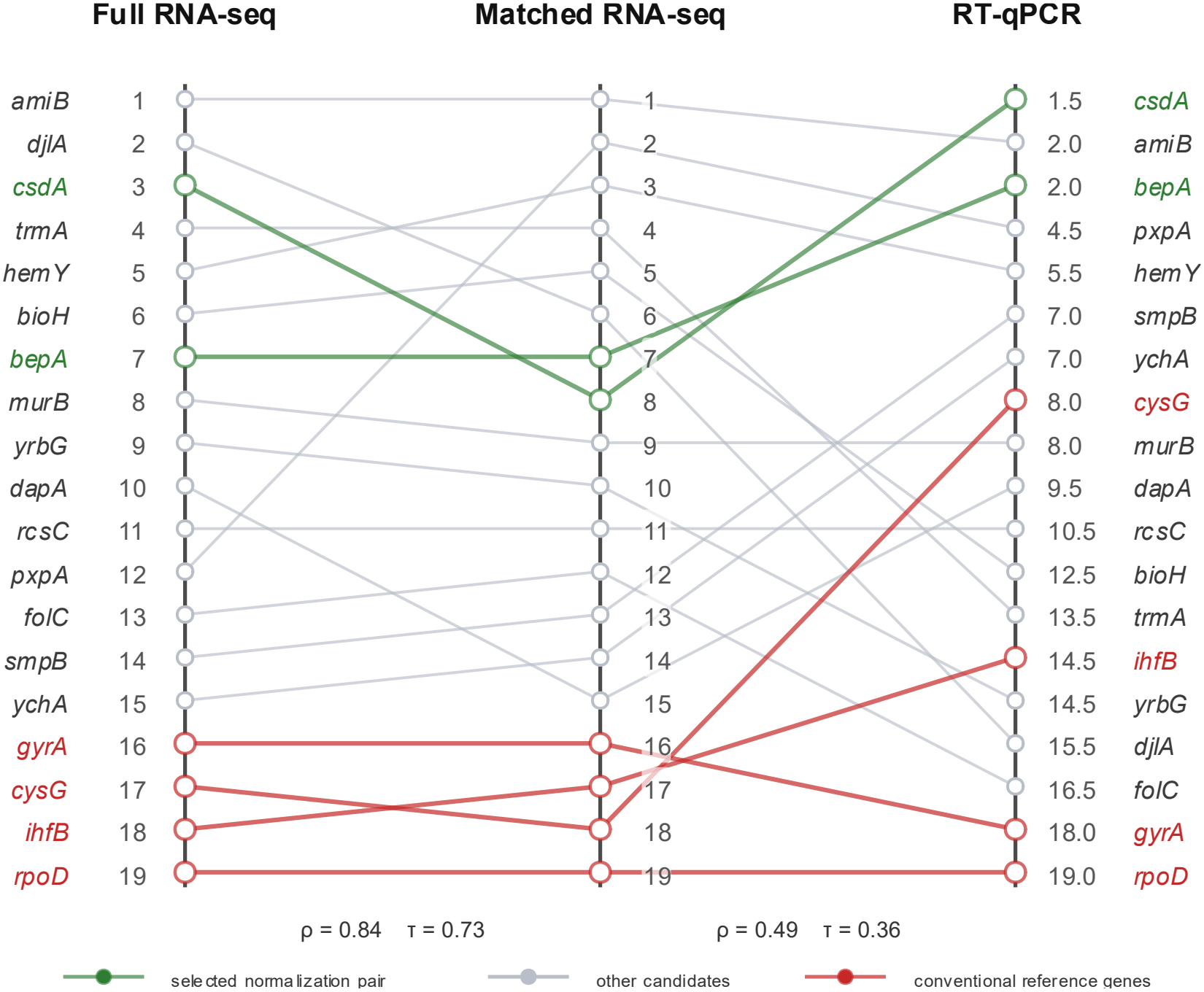
Cross-platform comparison of reference-gene rankings. Positions of the nineteen genes in the transcriptome-wide screen based on all 43 samples, in the ranking recalculated from the 22 samples matching the conditions measured by RT-qPCR, and in the experimental ranking obtained as the mean of the geNorm and NormFinder ranks. The selected normalization pair (*bepA*-*csdA*) is shown in green and the four conventional reference genes in red. Spearman’s ρ and Kendall’s τ between consecutive rankings are given below each transition.

The overall association was influenced substantially by the inclusion of the four conventional reference genes. When the comparison was restricted to the fifteen transcriptome-selected candidates, Spearman’s correlation with the experimental ranking decreased to ρ = 0.15 for the discovery ranking and ρ = 0.29 for the condition-matched ranking. Thus, restricting the transcriptome analysis to the conditions evaluated by RT-qPCR resulted in a modest improvement in rank correlation but did not substantially improve the agreement among the selected candidates. These findings indicate that transcriptome-wide screening was effective in prioritizing candidate reference genes, whereas their relative expression stability required further evaluation by RT-qPCR.

### Conventional reference genes under photodynamic stress

To assess the expression stability of the four conventional reference genes under photodynamic stress, their RT-qPCR measurements were normalized to the selected *bepA-csdA* pair. Each gene showed a significant difference from the untreated control in at least one treatment (Figure 4). The largest changes were observed for *rpoD*, which was upregulated in all five treatments, with log₂ fold changes ranging from 1.90 to 3.71 (p < 0.0001). This pattern was consistent with the RNA-seq results, which showed significant *rpoD* upregulation in all five corresponding contrasts (log₂ fold changes from 2.10 to 3.23, adjusted p < 0.05).

**Figure 4.**
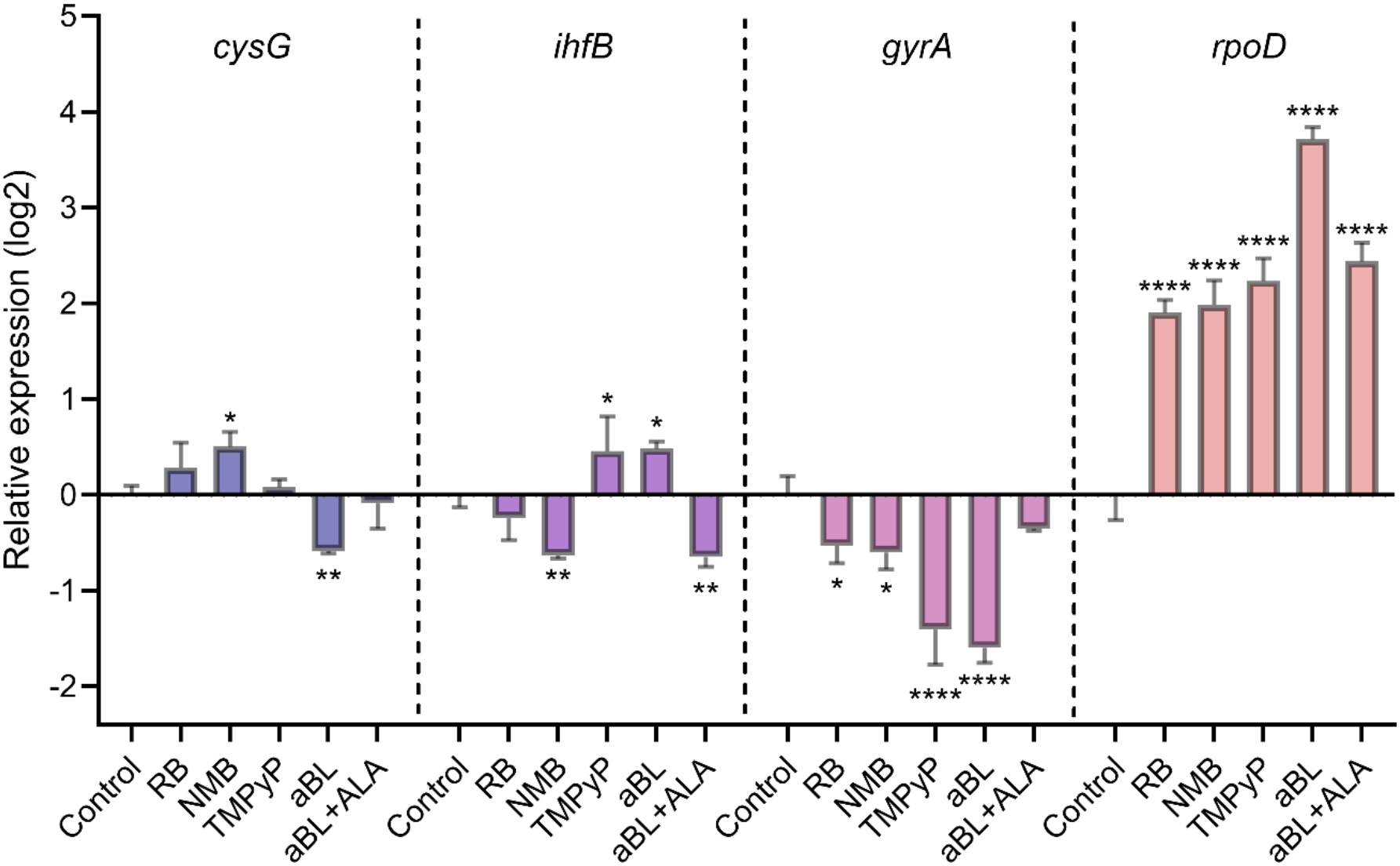
Expression of four conventional reference genes under photodynamic treatment. Efficiency-corrected relative quantities were normalized to the geometric mean of *bepA* and *csdA* and expressed as log₂ fold change relative to the mean of the untreated controls, which is therefore set to zero by definition. Bars show the mean of three independent biological replicates, and error bars show the standard deviation. Differences among the six conditions were tested separately for each gene by one-way ANOVA on log₂-transformed values, followed by Dunnett’s test comparing each treatment with the untreated control: *p < 0.05, **p < 0.01, ***p < 0.001, ****p < 0.0001; comparisons without an asterisk were not significant.

In contrast, *gyrA* showed treatment-dependent decreases in expression, with the largest reductions observed under TMPyP (log₂ fold change −1.41) and aBL (−1.60), both significant at p < 0.0001. The corresponding changes were smaller in magnitude in the RNA-seq data. Changes in *ihfB* and *cysG* were more modest, ranging from −0.65 to 0.48 and from −0.59 to 0.50 on the log₂ scale, respectively. Among the four conventional reference genes, *cysG* showed the greatest expression stability according to the combined geNorm and NormFinder ranking.

The transcriptome-based screening and RT-qPCR validation consistently identified *rpoD* as the least stable conventional reference gene. However, the relative ranking of the remaining genes differed between the two approaches. In particular, *gyrA* ranked highest among the conventional genes in the transcriptome-wide screening (144th of 1,916 genes) but was the second least stable gene in the experimental evaluation.

To demonstrate the practical impact of reference gene choice on biologically relevant targets, we examined *degP*, which encodes a key periplasmic chaperone/protease critical for *E. coli* to maintain membrane integrity, also under envelope stress responses triggered by photodynamic membrane damage. To illustrate the practical consequences of reference gene selection, previously obtained RT-qPCR measurements of *degP* ^22^ were analyzed using either the *bepA-csdA* pair or *rpoD* alone for normalization. Following aBL exposure, normalization to *bepA-csdA* indicated increased *degP* expression (log₂ fold change 2.26), consistent in direction with the corresponding RNA-seq result (3.70). In contrast, normalization to *rpoD* yielded an apparent decrease (log₂ fold change –1.46), reversing the direction of regulation (Figure 5). This example illustrates how the use of an unstable reference gene can substantially alter the interpretation of transcriptional responses.

**Figure 5.**
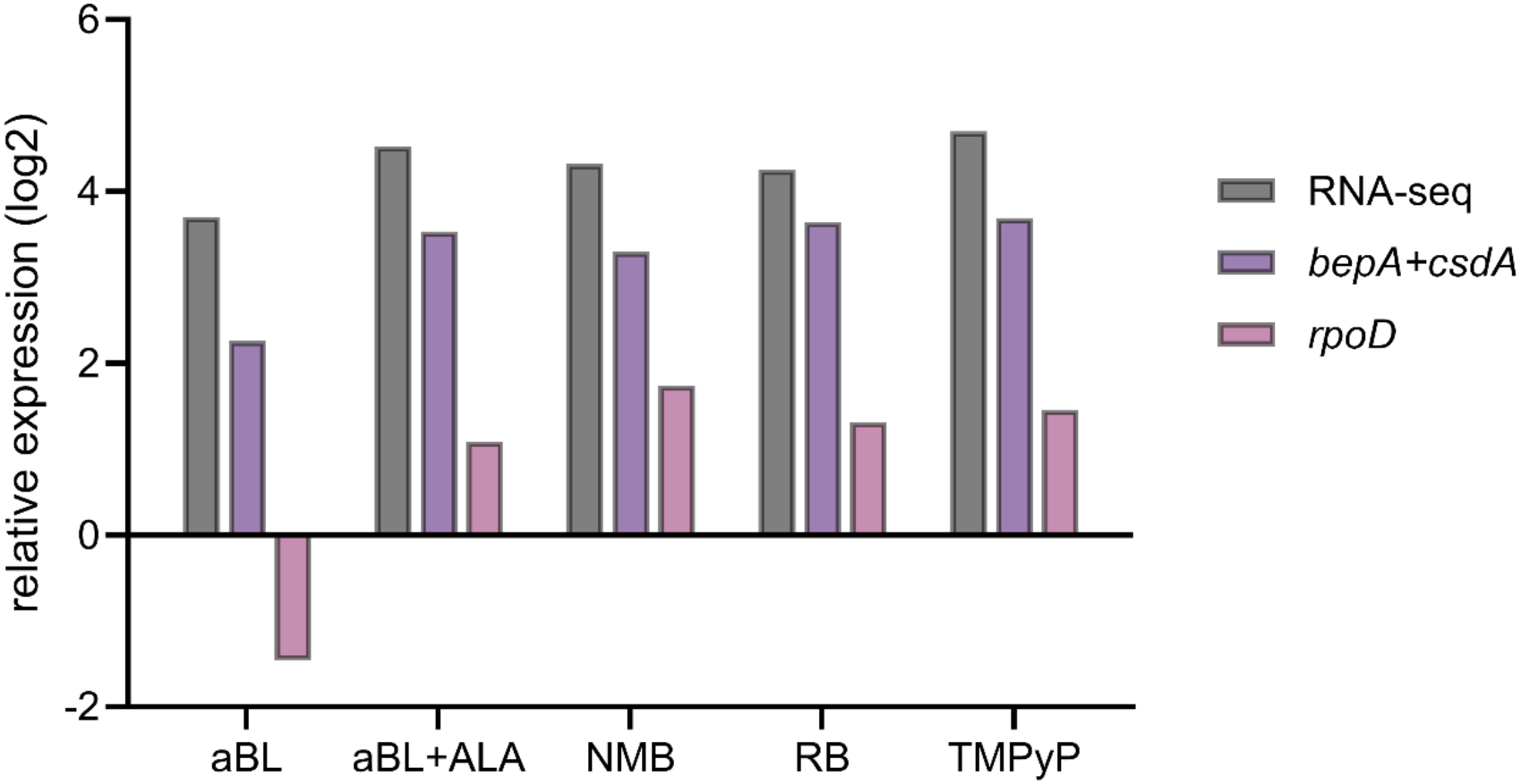
Effect of reference gene selection on RT-qPCR estimates of *degP* expression under photodynamic stress. RT-qPCR estimates of *degP* expression across five photodynamic treatments, normalized using either the recommended *bepA-csdA* pair or *rpoD* alone, compared with corresponding RNA-seq estimates. Values are expressed as log₂ fold changes relative to untreated controls. RT-qPCR results were calculated from three independent biological replicates per condition using efficiency-corrected relative quantities. Notably, following aBL treatment, normalization to *rpoD* reversed the apparent direction of *degP* regulation compared with both *bepA-csdA* normalization and RNA-seq.

## Discussion

Reverse transcription quantitative PCR (RT-qPCR) remains the key technique for targeted transcript quantification and for validating high-throughput transcriptomic datasets due to its unmatched sensitivity, specificity, and broad dynamic range. However, obtaining reliable and biologically meaningful expression data strictly depends on appropriate normalization against internal reference genes to cancel out non-biological technical noise arising from variations in sample input, RNA extraction yield, template integrity, and reverse-transcription efficiency ^1,7^. Historically, classical housekeeping genes, such as 16S rRNA (*rrsA*), *gyrA*, *rpoA*, and *rpoD*, were selected based on the assumption that their essential roles in central metabolism, transcription, or structural integrity guarantee constitutive and invariant transcript abundance ^4^. In laboratory practice, these conventional control genes were frequently adopted as legacy controls or unverified traditional defaults without empirical verification under specific experimental settings.

An extensive body of bacterial literature shows that no reference gene is universally stable across bacterial species, growth phases, or environmental stressors ^4,18,19^. Normalizing target gene expression against an unvalidated or differentially regulated reference transcript introduces severe systematic bias, distorting calculated fold-changes and potentially leading to erroneous biological conclusions ^4,7^. In bacterial systems, the assumption of invariant reference gene expression has been repeatedly disproven across diverse environmental and technological stresses. For instance, Zhou et al. demonstrated that conventional bacterial controls such as 16S rRNA (*rrsA*) and *ihfB* undergo major transcriptional shifts during recombinant protein overexpression in *E. coli*, introducing normalization deviations of up to 290% and severely misrepresenting target gene regulation ^5^. Similarly, evaluations in related Gram-negative pathogens, such as *Yersinia enterocolitica*, confirm that major sigma factors and classical control genes (including *rpoD*, *rpoB*, and 16S rRNA) fluctuate substantially across temperature shifts (22°C vs. 37°C) and strain serotypes, demonstrating that reliance on single unvalidated controls distorts quantitative analyses ^23^. Furthermore, 16S rRNA presents inherent limitations as a normalizer due to its extreme transcript abundance, distinct structural stability compared to mRNA, and susceptibility to sample-dependent ribodepletion efficiency during RNA-seq workflows ^4,18^.

To overcome these normalization pitfalls, statistical algorithms such as geNorm, NormFinder, BestKeeper, and RefFinder were established to evaluate expression stability and determine the minimum number of internal control genes required for accurate normalization ^1,2^. In particular, geNorm evaluates pairwise variation (V_n/n+1_) between consecutive normalization factors, establishing V_2/3_ < 0.15 as a widely accepted threshold where a combination of two reference genes is sufficient for reliable data normalization ^2,7,18^. Broad surveys of bacterial RT-qPCR literature highlight that while multi-algorithm evaluation has become standard, the initial candidate selection phase remains a critical bottleneck ^4^.

Antimicrobial photodynamic inactivation (aPDI) and antimicrobial blue light (aBL) represent light-based antimicrobial strategies that generate cytotoxic reactive oxygen species (ROS), including singlet oxygen, superoxide, hydrogen peroxide, and hydroxyl radicals ^8,24^. Because photodynamic ROS simultaneously attack multiple cellular structures, including bacterial cell membranes, peptidoglycan layers, functional proteins, and genomic DNA, light-based antimicrobials exhibit a low risk of selecting for stable genetic resistance compared to conventional antibiotics ^8,24^. However, exposure to sublethal or acute photodynamic stress triggers extensive, system-wide transcriptional reprogramming across bacterial genomes as cells activate complex physiological survival networks ^11,13^.

High-throughput transcriptomic mapping reveals that photodynamic treatments induce acute deregulation across diverse bacterial stress regulons ^11,13^. These transcriptional alterations encompass the activation of outer envelope stress responses and periplasmic chaperones (such as *cpxP*, *spy*, *ibpA*, *ibpB*, and *clpB*), oxidative stress detoxification systems (*oxyR*, *soxS*, *katE*, and *rpoE*), heat-shock folding machinery (*dnaK*, *groEL*), and SOS DNA repair pathways (*recA*, *lexA*, *umuC*, *umuD*, and *recX*) ^11,25–27^. Furthermore, studies utilizing chromosomally integrated transcriptional biosensors demonstrate that bacterial responses to photoinactivation are highly photosensitizer-specific and dependent on subcellular localization ^26^. For example, hydrophilic photosensitizers like methylene blue (MB) primarily generate cytosolic ROS that trigger internal oxidative stress (*oxyR*/*dps*), whereas hydrophobic amphiphilic compounds like silicon phthalocyanine (SiPc) accumulate in the cell envelope, predominantly provoking outer membrane stress (*spy*/*cpx*) ^26^.

Despite this massive transcriptional disruption, targeted RT-qPCR evaluations in photodynamic research have historically relied on single, conventional reference genes evaluated under isolated treatment conditions, posing a substantial risk of normalization bias when comparing diverse photodynamic modalities ^11,20^. For instance, in an RNA-seq study of *E. coli* subjected to sublethal aPDI with the photosensitizer SAPYR, 16S rRNA was employed as a single housekeeping control for RT-qPCR validation, even though the treatment significantly altered the expression of 1,666 bacterial genes ^11^. Similarly, evaluations in *Staphylococcus aureus* subjected to Rose Bengal or New Methylene Blue aPDI demonstrated that conventional control selection is highly photosensitizer-dependent (*ftsZ*/*gmk* for Rose Bengal vs. *ftsZ*/*proC*/*fabD* for New Methylene Blue), whereas 16S rRNA proved entirely unsuitable due to excessive transcript abundance ^20^.

In our current study, evaluating conventional *E. coli* reference genes (*cysG*, *gyrA*, *ihfB*, and *rpoD*) across five mechanistically distinct photodynamic and blue-light conditions revealed marked expression instability. Most notably, the widely used primary sigma factor *rpoD* exhibited strong upregulation across all photodynamic treatments, with log_2_ fold-change values ranging from 1.90 to 3.71 and a group mean fold-change of 2.98, ranking 1,848th out of 1,916 retained genes in RNA-seq stability and placing dead last (19th) in experimental RT-qPCR validation. This pronounced upregulation reflects the major physiological role of RpoD during acute stress adaptation, rendering it entirely unsuitable as a normalization control in photodynamic experiments. While Kruszewska-Naczk et al. identified *ihfB* as a stable candidate under specific 409 nm and 415 nm blue light conditions in *E. coli* ^21^, our broader multi-condition evaluation showed that *ihfB* ranked only 14.5th overall, highlighting that candidate stability under single-wavelength light exposure cannot be automatically generalized to diverse photosensitizer-mediated photodynamic modalities.

The arrival of high-throughput RNA sequencing (RNA-seq) has enabled a paradigm shift from testing predefined housekeeping panels to transcriptome-guided discovery, allowing unbiased identification of novel, non-classical control targets directly from genome-wide expression profiles ^18,19^. Conventional reference gene selection historically focused on a narrow range of classical housekeeping pathways, such as DNA topology and repair (*gyrA*, *gyrB*, *recA*), transcription (*rpoA*, *rpoB*, *rpoD*, *rho*), translation (*rrsA*), metabolism (*gapA*, *gmk*, *cysG*), and transport (*hcaT*, *idnT*). In contrast, our RNA-seq-based screening identified candidate reference genes representing a remarkably broad spectrum of cellular processes. These include peptidoglycan synthesis and remodeling (*murB*, *amiB*), outer membrane protein quality control and folding (*djlA*, *bepA*), envelope stress signaling (*rcsC*), putative ion transport (*yrbG*), amino acid biosynthesis and metabolism (*dapA*, *pxpA*), biotin and folate biosynthesis (*bioH*, *folC*), heme metabolism (*hemY*), sulfur mobilization and iron-sulfur cluster assembly (*csdA*), tRNA modification (*trmA*), and ribosome rescue (*smpB*), alongside the incompletely characterized target *ychA*. This functional diversity demonstrates how transcriptome-wide screening extends reference gene discovery beyond traditional metabolic housekeeping roles, enabling candidate selection based on empirically observed expression stability under photodynamic stress.

Recently, Sampathkumar et al. found that appropriately selected conventional reference genes worked comparably to RNA-seq-derived candidates, suggesting that systematic evaluation of existing candidates can provide a less resource-intensive alternative ^28^. Their findings in human and mouse cell culture models highlight that the benefit of transcriptome-guided selection may depend on the biological system and experimental conditions. Overall, these findings highlight the importance of considering a wider range of candidate genes and testing their expression stability to ensure reliable normalization of relative gene expression. Our findings both support and refine this perspective: while transcriptome-wide RNA-seq screening successfully prioritized novel candidates (*csdA*, *amiB*, *bepA*) that far outperformed traditional housekeeping choices (*rpoD*, *gyrA*, *ihfB*), experimental RT-qPCR validation across all five photodynamic conditions remained essential to establish the final optimal pair. The moderate correlation between RNA-seq and RT-qPCR rankings reflects the complementary nature of the two methods. RNA-seq acted as an indispensable genome-wide filter, successfully eliminating over 98% of unstable transcripts, including *rpoD*. Targeted RT-qPCR validation was then essential to fine-tune the rankings, as slight technical differences naturally occur between sequencing read counts and PCR amplification assays. These results confirm that while RNA-seq is vital for discovering novel reference candidates, experimental RT-qPCR validation remains necessary to select the final, optimal reference pair.

This context-dependency of reference gene stability is further illustrated by *cysG*. While Zhou et al. identified *cysG* as a highly stable reference gene during metabolic and recombinant protein overexpression stress in *E. coli* ^5^, our findings reveal that *cysG* ranked only 422nd in transcriptome-wide stability under photodynamic ROS stress, placing 8th in RT-qPCR stability. This discrepancy underscores that reference gene stability in *E. coli* is strictly context-dependent, and candidates validated under metabolic or growth-related stresses cannot be assumed to remain stable under acute light-induced ROS exposure.

By applying a composite stability pipeline to RNA-seq datasets and validating the 15 top-ranked candidates alongside four conventional genes across six experimental conditions, geNorm and NormFinder identified *csdA*, *amiB*, and *bepA* as the most stably expressed genes. geNorm pairwise variation analysis yielded V_2/3_ = 0.073, well below the standard 0.15 threshold, confirming that a two-gene combination is fully sufficient for accurate normalization across all photodynamic conditions tested. Accounting for both intra– and inter-group variance across distinct photodynamic modalities, the combination of *bepA* and *csdA* was established as the optimal two-gene reference standard.

The practical impact of this validated reference pair was demonstrated using the periplasmic chaperone/protease gene *degP* as a biological target. Following aBL exposure, normalizing *degP* expression against the validated *bepA-csdA* pair indicated clear transcript upregulation (log_2_ fold-change = 2.26), consistent in direction with RNA-seq profiling (log_2_ fold-change = 3.70). In sharp contrast, normalizing against the unstable conventional control *rpoD* yielded an apparent decrease in expression (log_2_ fold-change = –1.46), falsely reversing the biological direction of target gene regulation. This case study provides striking empirical proof that using unvalidated legacy controls can completely distort biological conclusions in bacterial stress transcriptomics.

Finally, certain considerations regarding the experimental scope of this study should be noted. Candidate gene selection and validation were conducted using the model reference strain *E. coli* BW25113 cultivated during the mid-logarithmic growth phase under photodynamic stress. While BW25113 serves as a standard parental reference strain, future investigations may extend this framework to evaluate whether the recommended *bepA-csdA* pair maintains its high expression stability across pathogenic clinical isolates, as well as distinct physiological states such as stationary-phase cells or biofilms. Because the ranking tool operates on any expression matrix, the same screening can be repeated for other strains, species or stress conditions.

## Conclusions

In conclusion, this study provides the first systematic, transcriptome-guided identification and experimental RT-qPCR validation of reference genes in *Escherichia coli* across multiple, mechanistically distinct photodynamic and blue-light treatments. We demonstrate that conventional housekeeping genes undergo substantial transcriptional deregulation under photodynamic stress, most notably *rpoD*, which exhibited strong upregulation across all treatment conditions and ranked last among all 19 genes evaluated by RT-qPCR. Crucially, we show that using an unstable reference such as *rpoD* can falsely reverse the apparent direction of target gene regulation (e.g., *degP*), leading to erroneous biological conclusions. To resolve this issue, genome-wide RNA-seq screening identified novel, non-classical candidates, specifically *csdA*, *amiB*, and *bepA*, that consistently outperformed traditional control genes. Pairwise variation analysis confirmed that a two-gene combination is sufficient for accurate normalization, with the *bepA***-***csdA* pair effectively eliminating normalization bias across distinct photodynamic modalities. Ultimately, we recommend adopting the validated *bepA***-***csdA* gene pair as a robust reference standard for quantitative RT-qPCR expression analysis in *E. coli* subjected to light-based antimicrobial strategies.

### Data and code availability

The RNA-seq data analyzed in this study were generated previously ¹³ and are available under accession GSE317397. The processed expression tables (TPM and expected counts for the 43 samples), the sample annotation, the twelve DESeq2 result tables, the complete stability ranking and the scripts used for the ranking and for Figure 1B are available at https://github.com/michal-szczesniak/refgene-ranker (release v1.0.0). The ranking procedure is also provided as RefGene Ranker, a command-line script and a single-file browser tool (https://michal-szczesniak.github.io/refgene-ranker/) that applies the same score to any gene-by-sample expression matrix; data loaded into the browser tool are processed locally.

## Authors’ contributions

NB-M provided data and performed data analysis and interpretation. AW provided data analysis. MWS supported data analysis and interpretation. MWS and MG contributed to study set-up, evaluated and interpreted the data. NB-M, AW, and MG wrote the manuscript. All authors read and approved the final manuscript.

## Acknowledgments

The authors thank the National BioResource Project (NBRP, NIG, Japan) for providing the *E. coli* BW25113 parental strain.

